# Protein language models miss activating mutations at regulatory interfaces: a mechanism-resolved analysis of glioma driver genes

**DOI:** 10.64898/2026.12.02.770896

**Authors:** Tahsien Al-Quraishi

## Abstract

Protein language models (PLMs) are entering clinical variant-interpretation pipelines, but their accuracy is usually reported for all variants together. We tested whether PLMs detect gain-of-function (GoF) glioma drivers as well as loss-of-function (LoF) drivers, why they fail, and what this means under clinical evidence thresholds. Eleven predictors, five of them PLMs, were benchmarked on glioma drivers in six GoF and six LoF genes against gnomAD variants, with within-gene normalisation, clustered bootstraps, and replication in germline variants and independent cohorts. We compared PLM and AlphaMissense scores across 231,990 substitutions and related them to conservation, burial, solvent accessibility, and protein interfaces. Every predictor scored GoF drivers below LoF drivers (raw AUROC gap 0.10 for AlphaMissense to 0.34 for ESM-1v). Within genes, the gap vanished for AlphaMissense but persisted for ESM-1v (0.14) and ESM-2 150M (0.22). Compared with AlphaMissense, PLMs under-weighted conserved residues and over-weighted disordered regions. GoF drivers in non-catalytic regulatory domains were surface-exposed, enriched at the PIK3CA–p85 and EGFR dimer interfaces, and missed most often (ESM-1v median detection 0.71 vs 0.97 for active-site drivers). Enlarging ESM-2 from 150M to 650M parameters recovered active-site but not regulatory drivers. Under ClinGen-calibrated thresholds, ESM1b gave benign-supporting evidence to 19 per cent of regulatory drivers, against 3 per cent for AlphaMissense and REVEL. Zero-shot PLMs therefore under-call activating drivers at regulatory interfaces, and variant-interpretation pipelines should weigh PLM evidence by gene mechanism and treat low scores in oncogene regulatory domains as uninformative rather than benign.

## 1 Introduction

Missense mutations define much of the molecular classification of diffuse glioma. IDH1 R132 and IDH2 R172 mutations separate IDH-mutant astrocytoma and oligodendroglioma from IDH-wildtype glioblastoma in the 2021 WHO classification (Louis et al, 2021; Yan et al, 2009). Activating mutations in EGFR, PIK3CA, PDGFRA and BRAF, and inactivating mutations in TP53, PTEN, NF1, ATRX, RB1 and CDKN2A, recur across the large genomic studies of the disease (Brennan et al, 2013; Cancer Genome Atlas Research Network, 2015; Ceccarelli et al, 2016). Clinical sequencing of gliomas also returns many rare missense variants of uncertain significance in these genes. For most, computational prediction is the only evidence available, and under ACMG/AMP guidelines it provides supporting evidence or, when calibrated, stronger evidence of pathogenicity (Richards et al, 2015; Pejaver et al, 2022).

Protein language models (PLMs) have become a leading class of variant effect predictor (VEP). Trained only on natural protein sequences, models such as ESM-1v and ESM-2 score a substitution by how much less likely the mutant residue is than the wild type, without any labelled variants (Meier et al, 2021; Rives et al, 2021; Lin et al, 2023). Their reported accuracy, however, is summarised across all variants, regardless of how they cause disease. Loss-of-function (LoF) variants usually destabilise or inactivate a protein, whereas gain-of-function (GoF) variants activate it, often with mild structural effects (Gerasimavicius et al, 2022). If PLMs detect the first kind well and the second poorly, pooled accuracy will overstate their value for oncogenes, which in glioma include the genes that drive targeted therapy decisions.

Several lines of work bear on this question. Independent benchmarks on deep mutational scanning data place unsupervised PLMs near the top of more than 50 VEPs (Livesey and Marsh, 2023; Notin et al, 2023; Livesey and Marsh, 2025); ESM1b outperformed established predictors on ClinVar, HGMD and deep mutational scanning labels (Brandes et al, 2023); and AlphaMissense, which combines AlphaFold structure with fine-tuning on population allele frequencies, reached state-of-the-art accuracy across clinical and experimental benchmarks (Cheng et al, 2023). Larger PLMs do not always predict fitness better: zero-shot accuracy falls beyond a moderate model size (Hou et al, 2026), which has been linked to how strongly a model prefers the wild-type sequence (Gordon et al, 2025) and to phylogenetic and sampling biases in likelihood (Pugh et al, 2025). These studies, however, report performance pooled over variants.

Mechanism-resolved studies tell a different story. Dominant GoF and dominant-negative variants have milder structural effects than LoF variants, and nearly all VEPs underperform on them (Gerasimavicius et al, 2022); non-LoF mechanisms underlie a large share of dominant disease (Badonyi and Marsh, 2025); and only 35% of curated GoF variants, against 55% of LoF variants, reach the strong-evidence threshold of REVEL (Hopkins et al, 2023). VEP accuracy also varies widely across genes (Fawzy and Marsh, 2024), and VEPs diverge from multiplexed assays at buried residues, charged surface residues and disordered regions (Livesey and Marsh, 2026; Fawzy and Marsh, 2025; Luppino et al, 2025). In cancer, oncogene mutations are structurally milder and more clustered than tumour-suppressor mutations (Chillón-Pino et al, 2024), structure-aware predictors re-identify known drivers better than evolution-only methods (Tran et al, 2025), and a pan-cancer benchmark found that 42 of 49 predictors, with PLMs among the most affected, score oncogene variants below tumour-suppressor variants (Lee, 2026). Supervised models can predict the mode of action directly (Stein et al, 2023; Zhong et al, 2025) or improve driver prediction from PLM embeddings (Tzavella et al, 2024; Yang et al, 2026), but they require labelled variants. These studies are compared with the present one in Table S14 in Online Resource 1.

What remains unclear is why zero-shot PLMs miss GoF variants: whether the deficit reflects the drivers’ structural location, their conservation, the substitutions involved or the way the protein is activated; whether a larger model removes it; and how often calibrated clinical thresholds (Pejaver et al, 2022; Bergquist et al, 2025) then assign benign evidence to real activating drivers.

No study has benchmarked zero-shot PLMs on glioma drivers or separated GoF drivers by activation mechanism, and a disease-specific panel in which the same activation mechanisms recur makes these questions answerable.

We therefore built a mechanism-resolved benchmark of glioma driver mutations with four objectives: (1) to compare how well 11 VEPs, five of them PLMs, separate GoF and LoF drivers from population variants, within genes as well as pooled, and to test the gap in germline variants, independent cohorts and cluster-bootstrap analyses; (2) to locate where PLMs and AlphaMissense disagree, across all possible substitutions, by amino acid, residue feature, protein domain and protein interface; (3) to test whether a domain-based activation mechanism and model size explain which drivers are missed; and (4) to quantify the clinical consequences by applying ClinGen-calibrated evidence thresholds (Pejaver et al, 2022; Bergquist et al, 2025) and evaluating a simple safeguard for decision-support systems.

## 2 Materials and methods

Fig. 1 shows the study design. We assembled driver, control, and germline variants in 12 glioma genes from public resources (Sect. 2.1) and scored them with 11 predictors (Sect. 2.2). Four analyses followed: a GoF–LoF benchmark (Sect. 2.3); a substitution-level comparison of PLMs with AlphaMissense, including structural features (Sect. 2.4); a resolution by domain-based activation mechanism and model size (Sect. 2.5); and an assessment under clinical evidence thresholds (Sect. 2.6). We assessed robustness with alternative control sets, cohorts, driver definitions, and gene-stratified analyses.

**Fig. 1.**
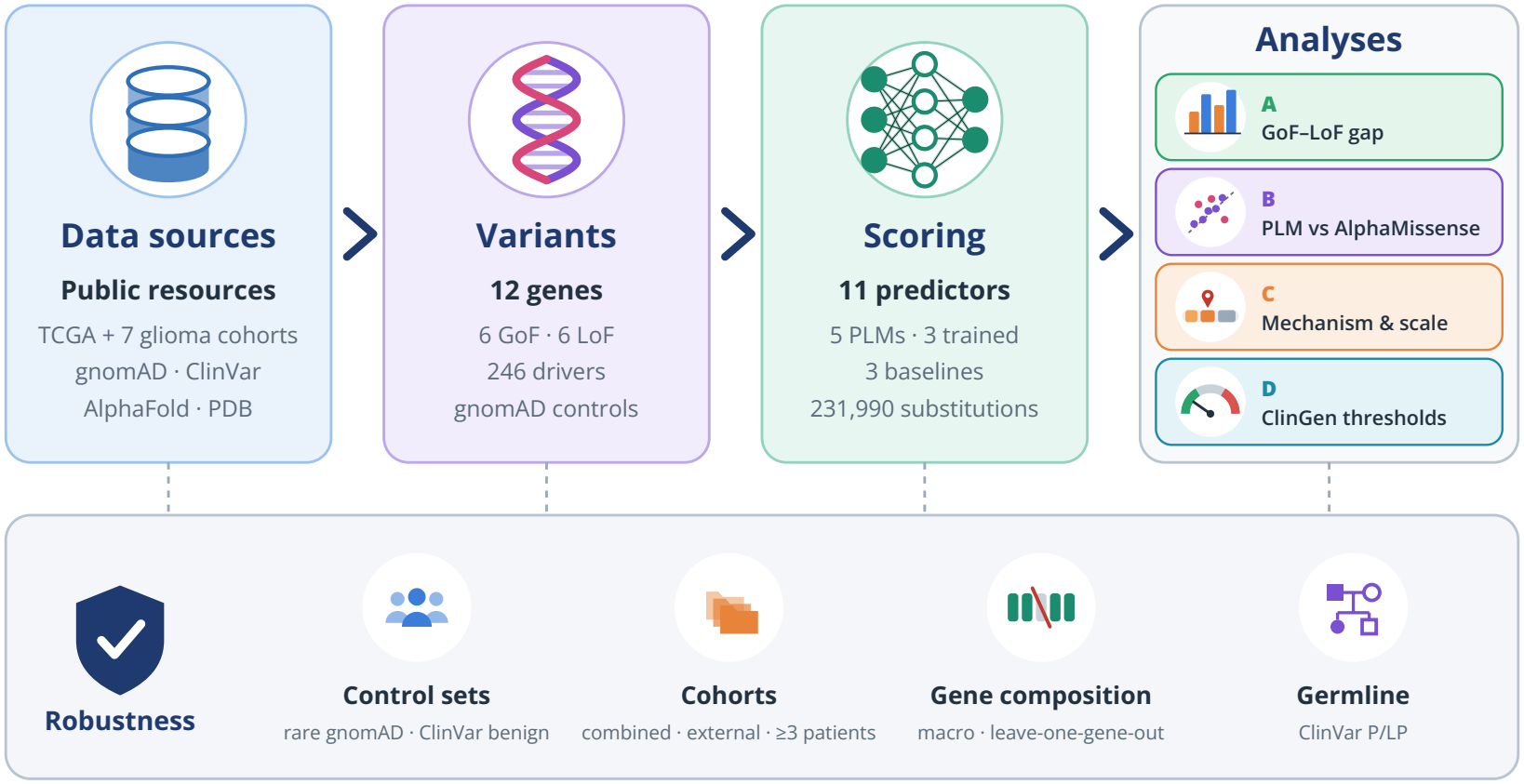
The benchmark runs from data sources to robustness assessment. GoF gain-of-function, LoF loss-of-function, P/LP pathogenic or likely pathogenic, PDB Protein Data Bank, PLM protein language model

### 2.1 Gene panel, variant sets and protein context

The panel comprised six GoF genes (IDH1, O75874; IDH2, P48735; EGFR, P00533; PIK3CA, P42336; BRAF, P15056; PDGFRA, P16234) and six LoF genes (TP53, P04637; PTEN, P60484; NF1, P21359; ATRX, P46100; RB1, P06400; CDKN2A, P42771). Tumour phenotypes are named with Human Phenotype Ontology (HPO) terms: glioma (HP:0009733), astrocytoma (HP:0009592), oligodendroglioma (HP:0033681) and glioblastoma (HP:0100843). We obtained canonical sequences and residue annotations from UniProt (The UniProt Consortium, 2023), and enumerated every possible single amino-acid substitution (19 per residue).

Primary drivers were missense mutations observed in at least two patients in the TCGA lower-grade glioma and glioblastoma PanCancer Atlas studies (Hoadley et al, 2018), retrieved from cBioPortal (Cerami et al, 2012; Gao et al, 2013), together with curated hotspots (Chang et al, 2016) (Note S1 in Online Resource 1). The combined cohort added seven non-TCGA adult glioma studies from cBioPortal: MSK 2018 and 2019, MSK IDH-mutant 2023, MSK oligodendroglioma 2017, CPTAC GBM 2021, UCSF LGG 2014 and Columbia GBM 2019. The external-only replication set comprised variants seen in at least two non-TCGA patients, excluding TCGA-recurrent variants and curated hotspots. Because recurrent variants in hypermutated, often temozolomide-treated, tumours can be passengers, we required a stricter driver set: at least three patients in the combined cohort and no curated hotspots. Controls were gnomAD v4 missense variants with allele count *≥* 2 (Karczewski et al, 2020), excluding drivers and ClinVar pathogenic or likely pathogenic variants (Landrum et al, 2018). Although gnomAD is not a purely benign set, it reflects the practical task of separating drivers from rare population variation. Alternative label sets were rare gnomAD variants (allele frequency *<* 10^−5^), ClinVar benign or likely benign variants as controls, and ClinVar pathogenic or likely pathogenic variants as germline positives.

We retrieved AlphaFold models (Jumper et al, 2021; Varadi et al, 2022) from the AlphaFold Protein Structure Database for the 11 proteins with full-length models; NF1 had none, so we excluded it from structural analyses. Experimental complexes were retrieved from the Protein Data Bank (Berman et al, 2000): p110*α* with the p85*α* niSH2 fragment (4OVU, Miller et al, 2014; 4JPS, Furet et al, 2013) and the EGFR ectodomain dimer bound to EGF (3NJP; Lu et al, 2010). We retrieved UniProt domain, topological domain, and DNA-binding annotations through the UniProt REST API.

### 2.2 Predictors and scoring

The 11 predictors spanned three approaches (Table 1). Five are population-free PLMs that use no human variant data: ESM-2 at 35M, 150M and 650M parameters (Lin et al, 2023), ESM-1v (Meier et al, 2021) and ESM1b (Brandes et al, 2023). Three are trained on clinical or population data: AlphaMissense (Cheng et al, 2023), REVEL (Ioannidis et al, 2016) and PolyPhen-2 (Adzhubei et al, 2010). Three are simple baselines: SIFT (Ng and Henikoff, 2003), phyloP (Pollard et al, 2010) and BLOSUM62 (Henikoff and Henikoff, 1992).

**Table 1.**
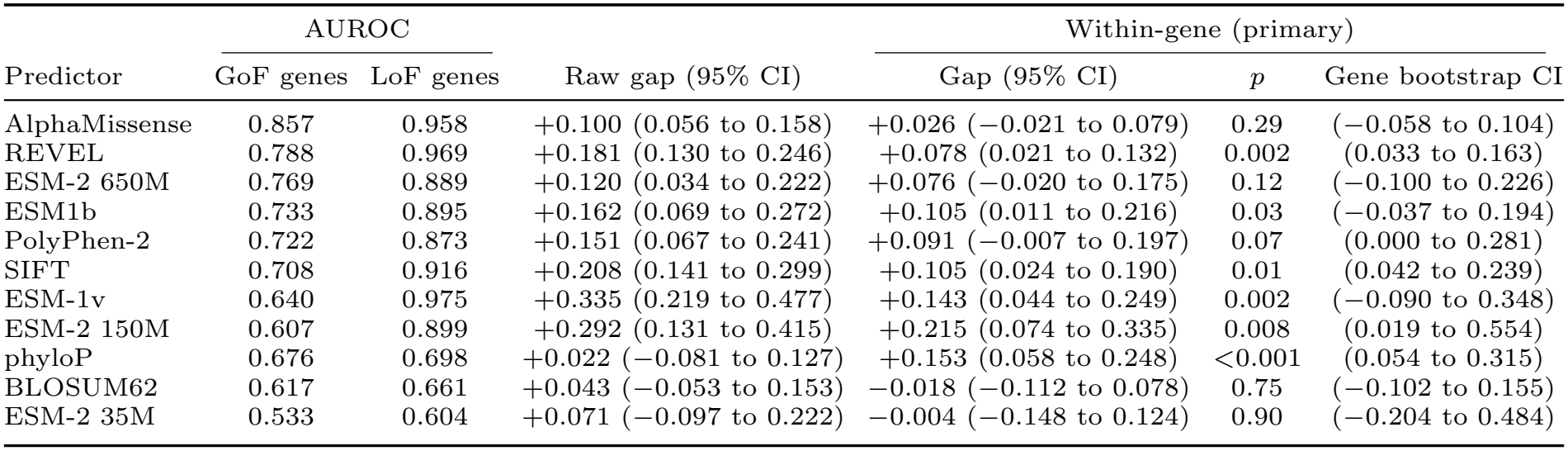
The gain-of-function deficit is smaller within genes and persists mainly for protein language models. TCGA drivers, complete cases (4,024 variants: 48 GoF and 65 LoF drivers; 2,013 and 1,898 controls). Raw gap = LoF AUROC − GoF AUROC. Within-gene gap: the same after converting scores to within-gene percentiles. Intervals and *p* values from 1,000 position-clustered bootstrap replicates; last column, 95% interval from the gene-level bootstrap. PLM protein language model

|  | AUROC |  |  | Within-gene (primary) |  |  |
| Predictor | GoF genes | LoF genes | Raw gap (95% CI) | Gap (95% CI) | *p* | Gene bootstrap CI |
|---|---|---|---|---|---|---|
| AlphaMissense | 0.857 | 0.958 | +0.100 (0.056 to 0.158) | +0.026 (−0.021 to 0.079) | 0.29 | (−0.058 to 0.104) |
| REVEL | 0.788 | 0.969 | +0.181 (0.130 to 0.246) | +0.078 (0.021 to 0.132) | 0.002 | (0.033 to 0.163) |
| ESM-2 650M | 0.769 | 0.889 | +0.120 (0.034 to 0.222) | +0.076 (−0.020 to 0.175) | 0.12 | (−0.100 to 0.226) |
| ESM1b | 0.733 | 0.895 | +0.162 (0.069 to 0.272) | +0.105 (0.011 to 0.216) | 0.03 | (−0.037 to 0.194) |
| PolyPhen-2 | 0.722 | 0.873 | +0.151 (0.067 to 0.241) | +0.091 (−0.007 to 0.197) | 0.07 | (0.000 to 0.281) |
| SIFT | 0.708 | 0.916 | +0.208 (0.141 to 0.299) | +0.105 (0.024 to 0.190) | 0.01 | (0.042 to 0.239) |
| ESM-1v | 0.640 | 0.975 | +0.335 (0.219 to 0.477) | +0.143 (0.044 to 0.249) | 0.002 | (−0.090 to 0.348) |
| ESM-2 150M | 0.607 | 0.899 | +0.292 (0.131 to 0.415) | +0.215 (0.074 to 0.335) | 0.008 | (0.019 to 0.554) |
| phyloP | 0.676 | 0.698 | +0.022 (−0.081 to 0.127) | +0.153 (0.058 to 0.248) | <0.001 | (0.054 to 0.315) |
| BLOSUM62 | 0.617 | 0.661 | +0.043 (−0.053 to 0.153) | −0.018 (−0.112 to 0.078) | 0.75 | (−0.102 to 0.155) |
| ESM-2 35M | 0.533 | 0.604 | +0.071 (−0.097 to 0.222) | −0.004 (−0.148 to 0.124) | 0.90 | (−0.204 to 0.484) |

ESM-2 (`esm2_t12_35M_UR50D, esm2_t30_150M_UR50D, esm2_t33_650M_UR50D`) and ESM-1v (`esm1v_t33_650M_UR90S_1` and `_2`) were run with the Hugging Face Transformers library (Wolf et al, 2020) using the wild-type-marginal score (Meier et al, 2021). For a protein sequence **x** with wild-type residue *w* at position *i*, one forward pass over the unmasked sequence gives the probabilities *p*(*x*_*i*_ = *a* | **x**) of each amino acid *a*, and the substitution *w → m* scores

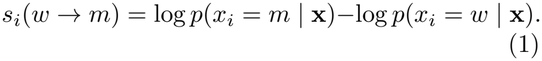

Sequences longer than 1,022 residues were scored in windows *W*_*i*_ of 1,022 residues with a step of 511, and log-probabilities at positions covered by several windows were averaged,

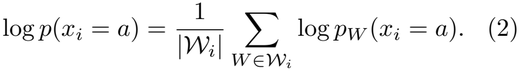

To test whether the scoring scheme affects the results, ESM-2 650M was also scored with the masked-marginal score (Meier et al, 2021), in which position *i* is replaced by the mask token before the forward pass, giving the masked sequence 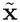 and

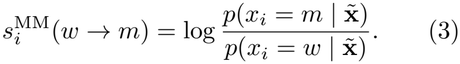

Because this needs one forward pass per position, it was computed for all driver positions in the eight genes of the mechanism analysis (IDH1, IDH2, EGFR, PIK3CA, BRAF, PDGFRA, TP53 and PTEN) and 40 randomly sampled positions per gene (random seed 7), 490 positions in total; long proteins were scored in a 1,022-residue window centred on the masked position.

We took AlphaMissense scores for canonical isoforms from the published predictions (Cheng et al, 2023). We obtained SIFT, PolyPhen-2 HDIV, REVEL, phyloP (100 vertebrates), and ESM1b scores from dbNSFP v4 (Liu et al, 2020), averaged over transcripts; these cover substitutions reachable by a single nucleotide change. All scores were oriented so that higher values indicate more damaging variants (PLM scores, SIFT and BLOSUM62 negated). The primary analysis used the 4,024 variants scored by all 11 predictors.

### 2.3 Discrimination, gap analysis and uncertainty

For *n*_1_ drivers with scores 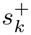 and *n*_0_ controls with scores 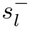, discrimination was measured by the area under the receiver operating characteristic curve,

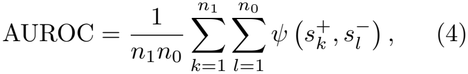

where *ψ*(*a, b*) = 1 if *a > b*, 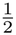 if *a* = *b* and 0 otherwise. AUROCs were computed separately for drivers in GoF genes and in LoF genes against controls in the same genes, and the GoF–LoF gap was

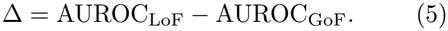

Because the two AUROCs are computed over different genes and controls, a raw gap can reflect differences between the genes’ control distributions as well as between drivers. Our primary estimate is the within-gene gap, computed after converting each predictor’s scores to percentiles within each gene, which removes gene-level shifts in score distributions; we report the raw gap alongside it.

DeLong variances (DeLong et al, 1988; Sun and Xu, 2014) treat variants as independent, but drivers cluster at the same residues (for example, five substitutions at IDH1 R132) and within genes. We therefore obtained confidence intervals and *p* values for the gaps with two cluster bootstraps of 1,000 replicates (Efron and Tibshirani, 1993): resampling residue positions with replacement within each gene, keeping all variants at a sampled position together, and resampling genes with replacement within the GoF and LoF classes. The position bootstrap is our primary interval; the gene bootstrap, with only six genes per class, is reported as a conservative bound. Per-gene AUROCs were given position-bootstrap intervals. We compared predictors on the same variants using paired DeLong tests. Macro AUROCs averaged per-gene AUROCs over genes with at least three drivers and ten controls, and leave-one-gene-out (LOGO) analyses recomputed the within-gene gap after removing each gene, provided at least five drivers remained in each class.

We planned the GoF–LoF gap, its robustness to control sets and cohorts, and the comparison of predictor classes before analysis. We added substitution-level, structural, mechanism, scale, masked-marginal, and clinical-threshold analyses as results developed or in response to review; read them as exploratory. We applied Bonferroni correction within each family of per-protein and per-domain tests.

### 2.4 Score normalisation, residue features and interfaces

Population-free PLMs were ESM-2 650M, ESM-1v and ESM1b; trained predictors were AlphaMissense, REVEL and PolyPhen-2. Because predictors use different scales, each predictor *k* was converted to z-scores,

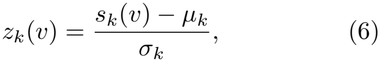

where *µ*_*k*_ and *σ*_*k*_ are the mean and standard deviation of its scores over the reference set. Class consensus scores averaged the z-scores within each class over the 53,867 substitutions scored by all six. For the substitution-level comparison, ESM-2 650M, ESM-1v and AlphaMissense were z-scored over all 231,990 substitutions, and the z-score difference was

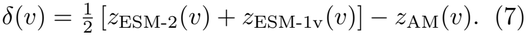

A positive *δ* means that PLMs rate a substitution as more damaging than AlphaMissense does; this follows the comparison of VEPs with multiplexed assays by Livesey and Marsh (2026). Because AlphaMissense scores are bimodal and PLM scores are skewed, all substitution-level analyses were repeated after a rank-based inverse normal transformation, 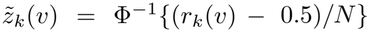, where *r*_*k*_(*v*) is the rank of *v* among the *N* substitutions and Φ^−1^ is the standard normal quantile function.

Burial of residue *i* was the number of C*α* atoms within 10 Å of its C*α* atom **c**_*i*_ in the AlphaFold model,

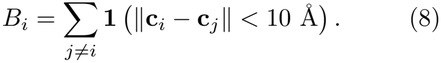

We computed relative solvent accessibility (RSA) as the Shrake–Rupley accessible area (Shrake and Rupley, 1973) in Biopython, divided by the theoretical maximum for the residue type (Tien et al, 2013); we treated residues with RSA *>* 0.25 as exposed. Interface residues were residues whose accessible area decreased by at least 1 Å^2^ on complex formation: the p110*α*–p85*α* interface of PIK3CA (4OVU and 4JPS) and the receptor–receptor and receptor–EGF interfaces of the EGFR ectodomain (3NJP). We mapped PDB numbering to UniProt numbering using the offset that maximised sequence identity. We used the pLDDT of the C*α* atom as model confidence, and pLDDT *<* 50 marked likely disorder. Residue-level conservation was the mean phyloP score over the dbNSFP substitutions at that position. For each protein, we correlated the per-residue mean *δ* with each feature using Spearman’s *ρ*, with Bonferroni correction across 11 proteins. We tested domain-level medians against zero with the Wilcoxon signed-rank test and applied Bonferroni correction across 18 domains with at least ten residues.

### 2.5 Domain-based mechanism classes, detection scores and model scale

We assigned GoF drivers to mechanism classes using a rule based only on UniProt domain boundaries. Active-site drivers were IDH1 R132 and IDH2 R172 and R140, which lie in the substrate-binding site (Dang et al, 2009). Non-catalytic regulatory drivers lay outside the catalytic domain in a domain that regulates it: the adaptor-binding, Ras-binding, C2 and helical domains of PIK3CA (Burke et al, 2012) and the extracellular domains of EGFR (residues 25–645) (Lee et al, 2006) and PDGFRA (24–528). Catalytic-domain activators lay in the kinase domain but outside the active site: PIK3CA residues 765–1051 (including H1047), EGFR 712–979, PDGFRA 593–954 and BRAF 457–717 (including V600) (Wan et al, 2004). We classed drivers in transmembrane, juxtamembrane, or C-terminal regions, and IDH1 drivers other than R132, as other (*n* = 6), and TP53 and PTEN drivers as the LoF group. This rule replaced an earlier two-class labelling, in which kinase-domain drivers of PIK3CA and BRAF were grouped with regulatory drivers; results under the earlier labelling, with PIK3CA H1047 excluded, are reported for comparison.

For a driver *d* in gene *g* with control set *C*_*g*_, the detection score was the fraction of same-gene controls it outscored,

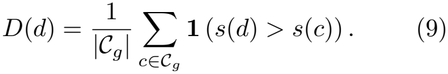

We provided bootstrap intervals for class medians and tested differences from the active-site class with a position-clustered bootstrap and two-sided Mann–Whitney tests; we also analysed the regulatory class without PIK3CA and without EGFR. We defined distance to the functional site as the C*α* distance to the nearest residue annotated as Active site, Binding site, or Site; within EGFR, PIK3CA, TP53, and PTEN, we converted distance and detection to within-gene percentile ranks and correlated them with Spearman’s *ρ*. To isolate model size, we compared the three ESM-2 models, which share architecture and training data, within each mechanism class. Positional sensitivity was the mean of − *s*_*i*_ over the 19 substitutions at a residue, expressed as a within-protein percentile; we tested its enrichment at functional sites and hotspot positions against 5,000 random position sets from the same protein.

### 2.6 Clinical evidence thresholds

Published ClinGen calibrations were applied to the raw scores of the three predictors for which they exist: REVEL (Pejaver et al, 2022) (BP4 *≤* 0.290; PP3 *≥* 0.644, moderate *≥* 0.773), AlphaMissense (Bergquist et al, 2025) (BP4 *≤* 0.169; PP3 *≥* 0.792, moderate *≥* 0.906) and ESM1b (Bergquist et al, 2025) (BP4 *≥* −6.3; PP3 *≤* −10.7, moderate *≤* −12.2). For each driver class and for gnomAD controls in GoF and LoF genes, we report the proportion of variants in the BP4 (benign supporting or stronger), indeterminate and PP3 ranges. We then evaluated a simple safeguard that a decision-support system could apply: not assigning BP4 to variants in the non-catalytic regulatory domains of the oncogenes. The benefit was the number of GoF drivers no longer assigned benign evidence, and the cost was the number of gnomAD controls in GoF genes that lost BP4.

Scores of the PLMs and AlphaMissense on a six-dimension biological-readiness rubric, rated independently by two raters, are reported in Note S2 in Online Resource 1. Analyses used Python 3.13 with PyTorch 2.15, Transformers 5.22, scikit-learn 1.9, SciPy 1.18, pandas 3.0, Biopython 1.88 and Matplotlib 3.11.

## 3 Results

We first report the GoF–LoF gap and its robustness (Sects. 3.1 and 3.2), then where PLMs and AlphaMissense disagree (Sect. 3.3), the role of activation mechanism, including individual drivers (Sect. 3.4), the effect of model size (Sect. 3.5) and the consequences under clinical evidence thresholds (Sect. 3.6).

### 3.1 PLMs show a gain-of-function deficit that persists within genes

The complete-case benchmark comprised 4,024 variants scored by all 11 predictors: 113 TCGA drivers (48 GoF, 65 LoF) and 3,911 gnomAD controls (2,013 in GoF genes and 1,898 in LoF genes). The combined cohort contained 246 drivers (90 GoF, 156 LoF), the external-only set 83, the stricter recurrence set 129 (53 GoF, 76 LoF), and the germline set 1,092 ClinVar pathogenic or likely pathogenic variants (142 in GoF genes, 950 in LoF genes). Predictors within each class agreed more with each other than across classes. Over the 53,867 substitutions scored by all six main predictors, the mean Spearman correlation was 0.70 among the trained predictors, 0.54 among the three main PLMs and 0.53 between the classes.

All 11 predictors had a positive raw gap, discriminating LoF drivers from controls better than GoF drivers, and the gap was significant for eight under the position bootstrap (Table 1; Fig. 2). Raw gaps ranged from 0.100 for AlphaMissense (AUROC 0.857 vs 0.958) to 0.335 for ESM-1v (0.640 vs 0.975) and 0.292 for ESM-2 150M (0.607 vs 0.899).

**Fig. 2.**
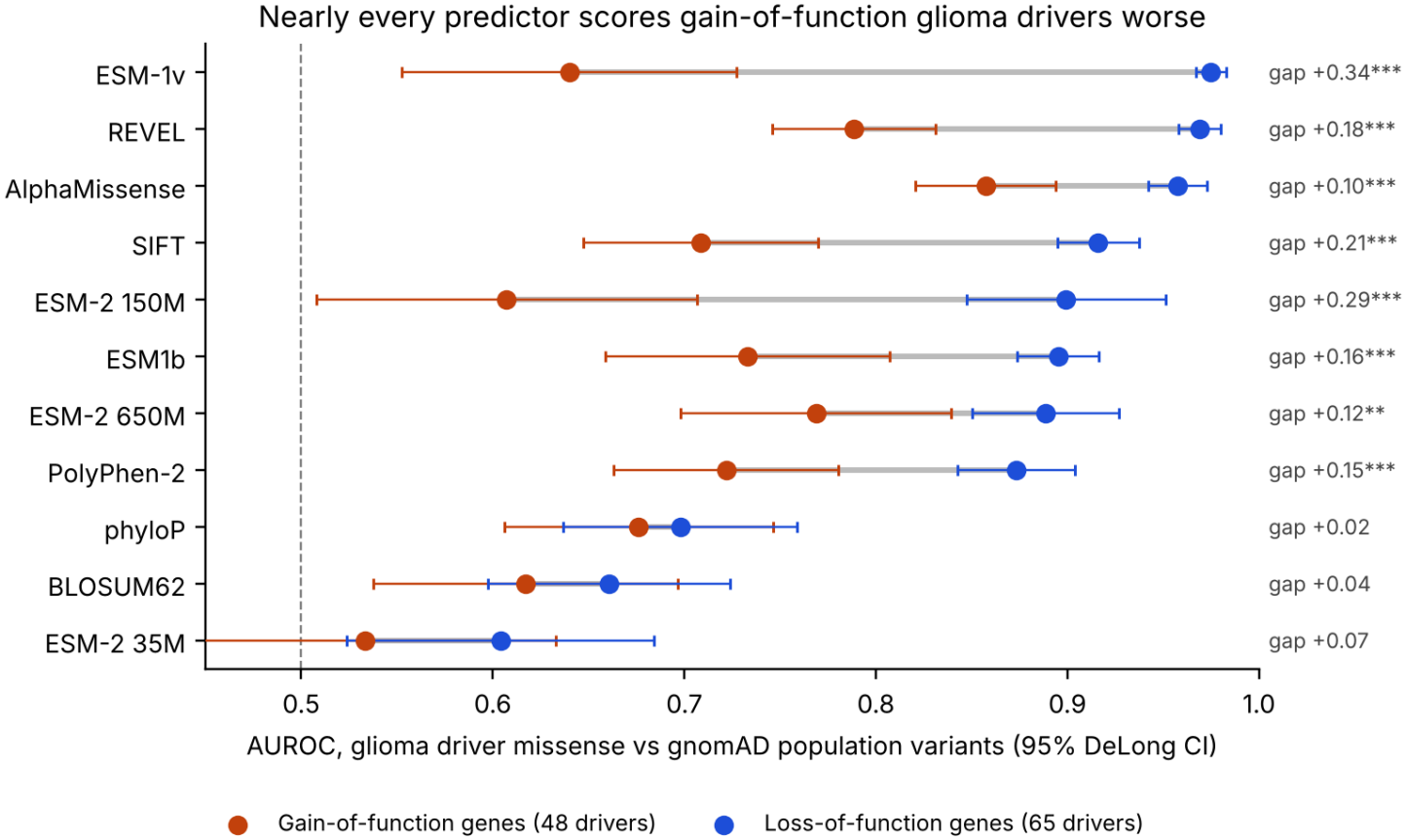
Gain-of-function glioma drivers are scored lower than loss-of-function drivers by every predictor. Raw AUROC for TCGA drivers against gnomAD variants in the same genes, for GoF genes (orange; 48 drivers) and LoF genes (blue; 65 drivers); bars show 95% DeLong intervals. Right, LoF − GoF gap; ^*∗∗*^*p <* 0.01, ^*∗∗∗*^*p <* 0.001. Table 1 reports within-gene gaps. AUROC area under the receiver operating characteristic curve, GoF gain-of-function, LoF loss-of-function

Part of the raw gap reflected differences between genes rather than between drivers. After within-gene normalisation, the AlphaMissense gap fell to 0.026 (95% CI −0.021 to 0.079) and was no longer significant. The gap persisted for ESM-1v (0.143, 0.044 to 0.249; *p* = 0.002), ESM-2 150M (0.215, 0.074 to 0.335; *p* = 0.008), ESM1b (0.105, 0.011 to 0.216; *p* = 0.03) and REVEL (0.078, 0.021 to 0.132; *p* = 0.002), but not for ESM-2 650M (0.076, − 0.020 to 0.175; *p* = 0.12). The gene-level bootstrap, which treats the six genes in each class as the sampling units, gave intervals that included zero for ESM-1v, ESM1b and ESM-2 650M and excluded it only for REVEL, SIFT, phyloP and ESM-2 150M (Table 1; Table S8 in Online Resource 1). With six genes per class, gene-level inference about a pooled gap is necessarily weak, which is why the mechanism analyses below compare drivers within the same genes.

At class level, a consensus of the three main PLMs reached AUROC 0.750 on GoF drivers and 0.964 on LoF drivers, a raw gap of 0.214 (95% CI 0.14–0.29), and a consensus of the three trained predictors reached 0.822 and 0.973, a gap of 0.151 (0.11–0.20; Fig. 3a). Individual PLMs also failed on different drivers. In paired DeLong tests, ESM-1v was 0.129 lower than ESM-2 650M on GoF drivers (*p* = 3.1 *×* 10^−5^) but 0.086 higher on LoF drivers (*p* = 4.6 *×* 10^−6^), so their pooled AUROCs were indistinguishable (0.832 vs 0.836, *p* = 0.82; Table S2 in Online Resource 1).

**Fig. 3.**
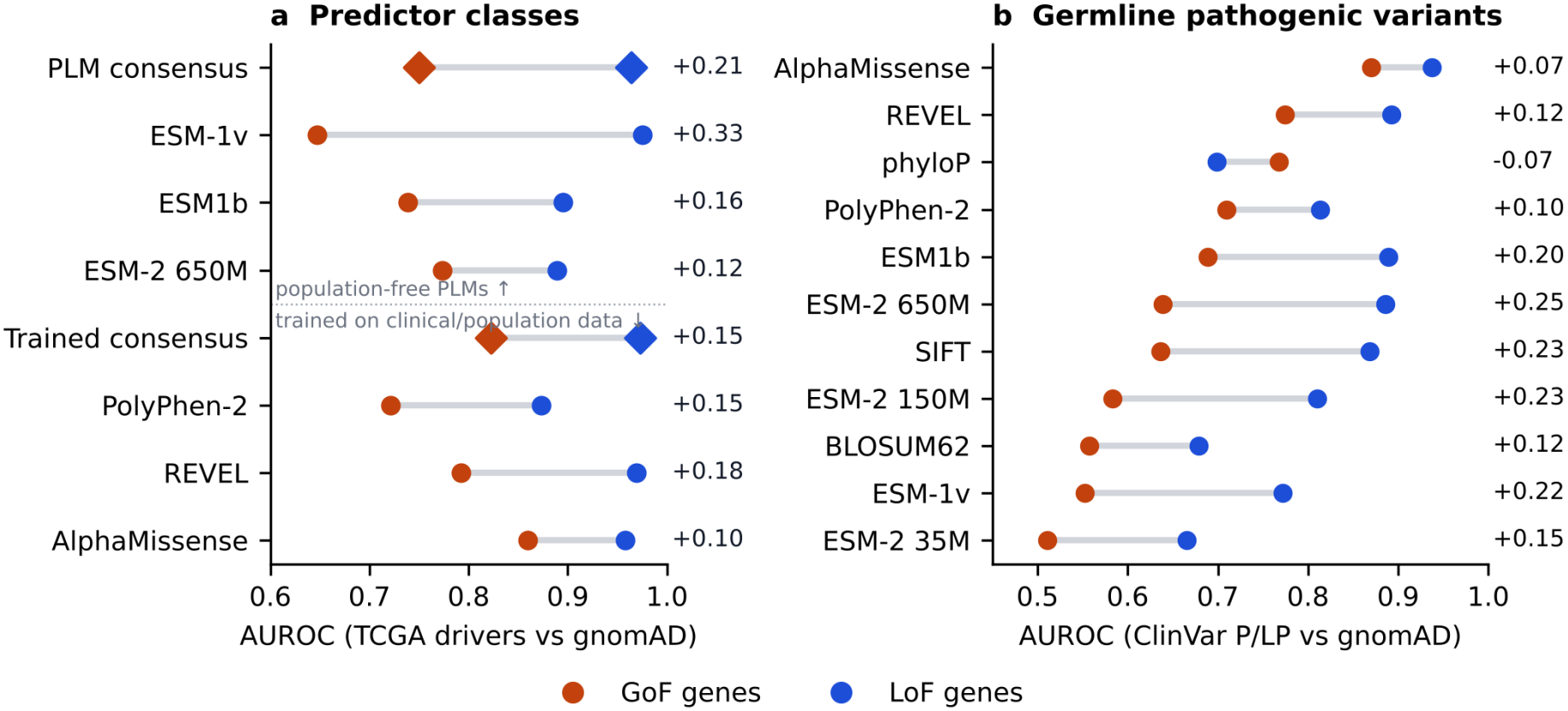
The gain-of-function deficit is larger for protein language models and recurs in germline variants. **a** AUROC for GoF-gene (orange) and LoF-gene (blue) drivers against gnomAD controls for individual predictors and class consensus scores (diamonds), over 53,867 variants scored by all six. **b** The same comparison with ClinVar pathogenic or likely pathogenic variants as positives (142 in GoF genes, 950 in LoF genes). Numbers give the LoF − GoF gap. AUROC area under the receiver operating characteristic curve, GoF gain-of-function, LoF loss-of-function, PLM protein language model

### 3.2 The deficit is robust across variant sets and cohorts

The same pattern held for germline pathogenic variants. With the 1,092 ClinVar pathogenic or likely pathogenic variants as positives, every predictor except phyloP again discriminated LoF-gene variants better (Fig. 3b). The gap was 0.247 for ESM-2 650M, 0.220 for ESM-1v and 0.201 for ESM1b, against 0.067 for AlphaMissense and 0.118 for REVEL. Because ClinVar labels overlap the training or calibration data of the trained predictors, their smaller gaps here should be read with caution.

The somatic gap was robust to the choice of controls, cohort and driver definition (Table 2). AlphaMissense was tuned on population allele frequencies (Cheng et al, 2023), so gnomAD controls may have favoured it. Restricting controls to rare variants left every gap within 0.01 of its original value. With ClinVar benign controls, the gap disappeared for AlphaMissense, REVEL and PolyPhen-2 but remained significant for four PLMs: ESM-2 150M (0.225), ESM-1v (0.195), ESM-2 650M (0.091) and ESM1b (0.086).

**Table 2.** The gain-of-function deficit was robust to control set, cohort and driver definition. Raw LoF − GoF AUROC gaps. Columns 2–3: TCGA drivers against rare gnomAD controls (allele frequency *<* 10^−5^) and ClinVar benign controls. Columns 4–6: combined cohort (246 drivers), external-only replication (83 drivers) and drivers seen in at least three patients without curated hotspots (129 drivers), gnomAD controls. Columns 7–8 (combined cohort): macro gap from per-gene AUROCs (95% bootstrap CI); smallest leave-one-gene-out (LOGO) within-gene gap and the gene removed. In columns 4–5 ESM-1v is the mean of ensemble models 1 and 2. ^*∗*^*p <* 0.05, ^*∗∗*^*p <* 0.01, ^*∗∗∗*^*p <* 0.001 (DeLong; position bootstrap for column 6)

|  | Control set (TCGA) |  | Cohort or driver set (gnomAD) |  |  | Gene stratification (combined) |  |
| Predictor | Rare gnomAD | ClinVar benign | Combined | External only | Recurrence ≥ 3 | Macro (95% CI) | Min. LOGO (gene) |
|---|---|---|---|---|---|---|---|
| AlphaMissense | +0.11<sup>***</sup> | +0.01 | +0.11<sup>***</sup> | +0.14<sup>***</sup> | +0.08<sup>***</sup> | +0.09 (0.05 to 0.15) | −0.03 (EGFR) |
| REVEL | +0.19<sup>***</sup> | +0.02 | +0.19<sup>***</sup> | +0.21<sup>***</sup> | +0.17<sup>***</sup> | +0.16 (0.12 to 0.20) | +0.01 (PTEN) |
| ESM-2 650M | +0.12<sup>**</sup> | +0.09<sup>*</sup> | +0.15<sup>***</sup> | +0.18<sup>**</sup> | +0.10<sup>*</sup> | +0.08 (0.04 to 0.13) | −0.03 (PIK3CA) |
| ESM1b | +0.16<sup>***</sup> | +0.09<sup>*</sup> | +0.19<sup>***</sup> | +0.24<sup>***</sup> | +0.13<sup>***</sup> | +0.12 (0.07 to 0.18) | +0.02 (PIK3CA) |
| PolyPhen-2 | +0.16<sup>***</sup> | 0.00 | +0.14<sup>***</sup> | +0.14<sup>**</sup> | +0.13<sup>***</sup> | +0.15 (0.10 to 0.19) | 0.00 (IDH1) |
| SIFT | +0.21<sup>***</sup> | +0.05 | +0.22<sup>***</sup> | +0.23<sup>***</sup> | +0.19<sup>***</sup> | +0.19 (0.12 to 0.25) | +0.02 (PTEN) |
| ESM-1v | +0.34<sup>***</sup> | +0.20<sup>***</sup> | +0.35<sup>***</sup> | +0.37<sup>***</sup> | +0.33<sup>***</sup> | +0.12 (0.07 to 0.17) | −0.01 (PIK3CA) |
| ESM-2 150M | +0.29<sup>***</sup> | +0.22<sup>***</sup> | +0.24<sup>***</sup> | +0.20<sup>**</sup> | +0.24<sup>**</sup> | +0.31 (0.25 to 0.38) | +0.03 (PIK3CA) |
| phyloP | +0.02 | −0.01 | −0.01 | −0.07 | +0.02 | +0.14 (0.06 to 0.22) | −0.02 (TP53) |
| BLOSUM62 | +0.05 | −0.01 | 0.00 | −0.07 | −0.01 | −0.02 (−0.10 to 0.06) | −0.11 (PIK3CA) |
| ESM-2 35M | +0.07 | 0.00 | +0.06 | +0.01 | +0.03 | +0.12 (0.04 to 0.20) | −0.12 (PTEN) |

In the combined cohort, the raw gap persisted (AlphaMissense 0.11, ESM-2 650M 0.15, ESM-1v 0.35), and within genes it remained significant for ESM-1v (0.110; *p* = 0.008) and ESM-2 150M (0.108; *p* = 0.018). In the 83 drivers recurrent only outside TCGA, the gap was significant for all eight predictors with LoF AUROC above 0.85. Requiring at least three patients and omitting curated hotspots left 53 GoF and 76 LoF drivers, and the gaps were essentially unchanged (AlphaMissense 0.08, ESM-2 650M 0.10, ESM1b 0.13, ESM-1v 0.33; Table S9 in Online Resource 1).

LOGO analyses showed that the pooled PLM deficit depends on PIK3CA, and AlphaMissense’s on EGFR (Table S4 in Online Resource 1). Per-gene AUROCs for PIK3CA were 0.48 for ESM-1v and 0.61 for ESM-2 650M, against 0.89 for AlphaMissense, with position-bootstrap intervals that did not overlap (0.38–0.59 and 0.53–0.70 vs 0.83–0.94; Table S1 in Online Resource 1).

### 3.3 PLMs and AlphaMissense diverge at conserved, aromatic and interface residues

The z-score comparison yielded 231,990 substitution-level differences across the 12 proteins, 178,049 of which were in the 11 proteins with an AlphaFold model. Differences computed after rank-based normalisation correlated closely with the z-score differences (Spearman *ρ* = 0.83), and every result below held under both normalisations (Table S10 in Online Resource 1). The disagreement depended strongly on the residues involved (Fig. 4). Substitutions of aromatic wild-type residues were rated less damaging by PLMs than by AlphaMissense, most strongly for tryptophan; W*→* L had a mean difference of − 0.95. In contrast, PLMs rated substitutions from polar wild types to hydrophobic residues as more damaging (mean difference +0.37), as did several conservative changes such as K*→* R (+0.80) and S*→* C (+0.99). AlphaMissense therefore appears to weight the structural importance of large aromatic residues more than the PLMs do. The PLMs, in turn, penalise some substitutions that keep the residue’s physicochemical character, consistent with scoring by sequence likelihood rather than by structural impact.

**Fig. 4.**
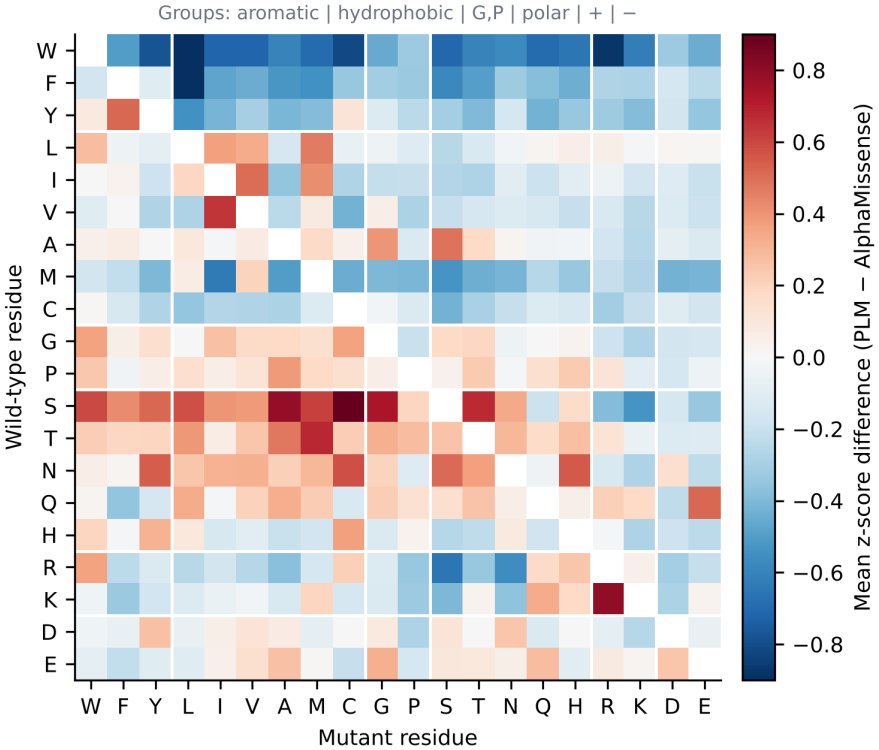
Protein language models and AlphaMissense disagree by amino-acid substitution. Mean z-score difference (PLMs − AlphaMissense) over all substitutions with the given wild-type (rows) and mutant (columns) residues across the 12 proteins. Red, substitutions that PLMs rate as more damaging; blue, substitutions that AlphaMissense rates as more damaging. PLM protein language model

Among residue features, conservation showed the strongest relationship with the z-score difference (pooled Spearman *ρ* = − 0.31; − 0.37 after rank normalisation; *p <* 10^−100^). The correlation was negative and significant after Bonferroni correction in all 11 proteins (Fig. 5a; Table S7 in Online Resource 1), so PLMs rate substitutions at the most conserved positions as less damaging than AlphaMissense does (Fig. 5c).

**Fig. 5.**
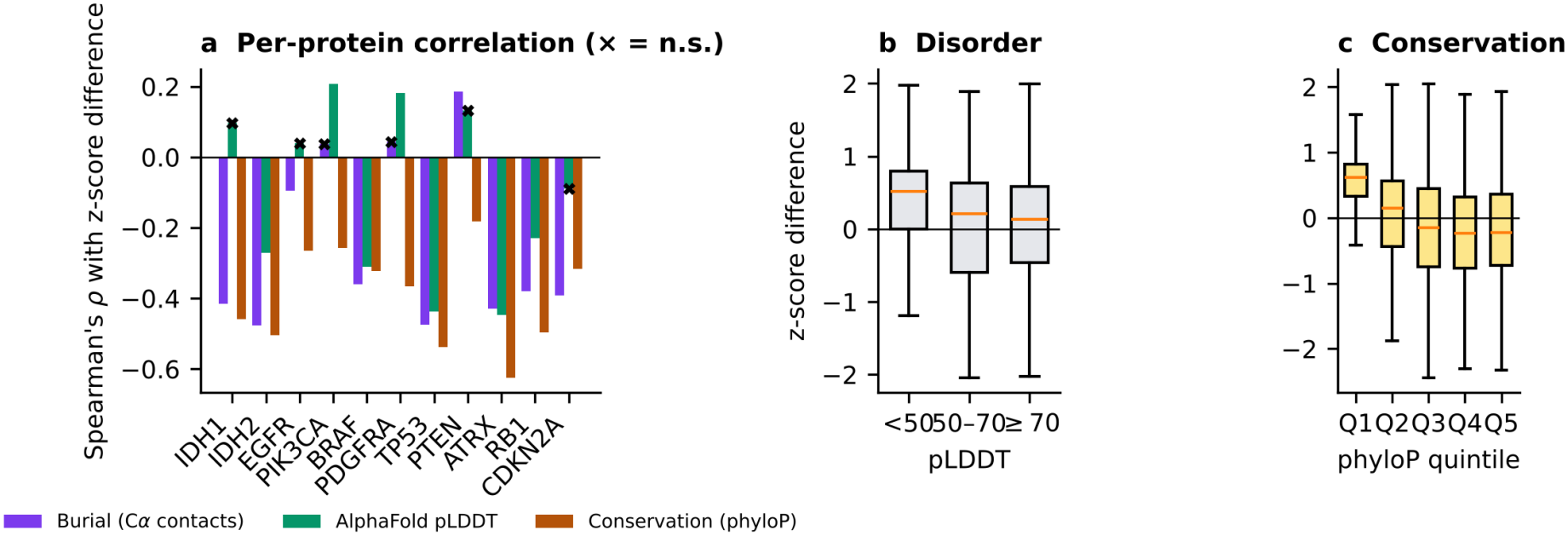
The difference between protein language model and AlphaMissense scores tracks conservation, disorder and burial. **a** Spearman correlation between the per-residue mean z-score difference (PLMs − AlphaMissense) and burial (C*α* atoms within 10 Å), AlphaFold pLDDT and conservation (phyloP), per protein; *×*, not significant after Bonferroni correction. **b** z-score difference by pLDDT band (9,371 residues). **c** z-score difference by conservation quintile. Boxes show the interquartile range, centre lines the median and whiskers extend to 1.5 times the interquartile range. pLDDT predicted local distance difference test, PLM protein language model

Disordered regions were rated more damaging by PLMs. The mean z-score difference was +0.35 where pLDDT was below 50 and +0.05 where it was at least 70 (*p* = 7 *×* 10^−81^; Fig. 5b). AlphaMissense, calibrated on population variation that is enriched in disordered regions, assigns these regions low scores. VEPs as a group are known to under-predict damage in disordered regions (Fawzy and Marsh, 2025; Luppino et al, 2025; Livesey and Marsh, 2026); within that pattern, AlphaMissense is the more lenient of the two approaches here.

Burial correlated negatively with the z-score difference overall (*ρ* = − 0.22) and in 8 of 11 proteins, and solvent accessibility correlated positively (*ρ* = +0.23; +0.31 after rank normalisation). PIK3CA and PDGFRA showed no burial correlation, EGFR only a weak one (*ρ* = −0.10), and PTEN a positive one (Fig. 5a). Thus, for GoF genes driven by regulatory regions, burial explained little of the disagreement.

At the level of protein domains, PIK3CA showed the most striking pattern (Fig. 6a; Table S5 in Online Resource 1). In its adaptor-binding, Ras-binding and C2 domains, PLMs rated substitutions as substantially less damaging than AlphaMissense (median differences −0.60, −0.80 and −0.56; all *p*_Bonf_ *<* 0.001). In the helical domain, the difference was close to zero, and in the kinase domain, PLMs rated substitutions slightly more damaging (+0.17). These N-terminal domains mediate the inhibitory contacts with the regulatory subunit that oncogenic mutations relieve (Burke et al, 2012). In EGFR, BRAF and PTEN, PLMs rated every annotated domain as more damaging than AlphaMissense did (Fig. 6b). The two approaches agreed closely at the IDH1 active site and across the TP53 DNA-binding domain (median +0.06, not significant; Fig. 6c,d), where most LoF drivers lie. Domain medians had the same sign under both normalisations in 17 of 18 domains.

**Fig. 6.**
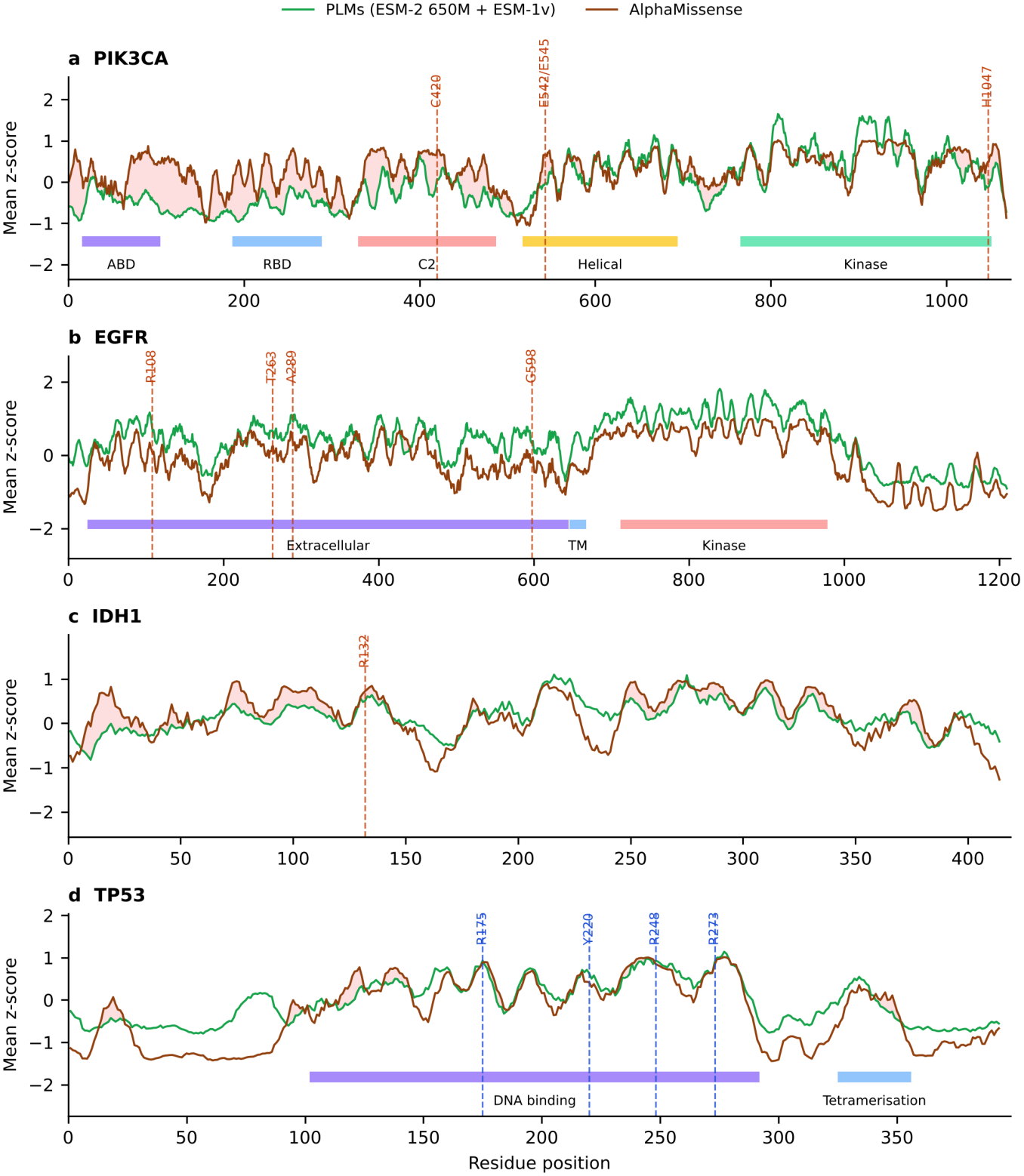
Protein language model and AlphaMissense profiles along four glioma driver proteins. Moving averages (nine residues) of the mean z-score over all substitutions at each residue for the PLMs (green; ESM-2 650M and ESM-1v) and AlphaMissense (brown). Shading marks regions where AlphaMissense scores higher; bars, UniProt domains; dashed lines, glioma hotspot positions. **a** PIK3CA. **b** EGFR. **c** IDH1. **d** TP53. PLM protein language model

Experimental complexes confirmed that the PIK3CA and EGFR drivers concentrate at protein interfaces (Fig. S2 and Table S11 in Online Resource 1). Ten of 25 PIK3CA driver positions lay at the p110*α*–p85*α* interface, against 11% of all residues (odds ratio 5.8, Fisher *p* = 1.3 *×* 10^−4^), and 8 of 23 EGFR ectodomain driver positions lay at the receptor dimer or EGF interface, against 15% of residues (odds ratio 3.1, *p* = 0.016). Among exposed residues, PLMs rated interface residues as less damaging relative to AlphaMissense than other exposed residues: median z-score difference −0.63 vs +0.02 in PIK3CA (*p* = 3.6 *×* 10^−7^) and +0.31 vs +0.80 in EGFR (*p* = 1.5 *×* 10^−11^).

### 3.4 Drivers in non-catalytic regulatory domains are missed most

Under the domain rule, 10 GoF drivers in the combined cohort were active-site, 62 non-catalytic regulatory (26 in PIK3CA, 29 in EGFR and 7 in PDGFRA), 16 catalytic-domain activators (7 in PIK3CA, including H1047R; 4 in EGFR; 3 in BRAF; 2 in PDGFRA) and 6 other. The stronger predictors detected active-site and LoF drivers almost perfectly, but not non-catalytic regulatory drivers (Table 3; Fig. 7). For ESM-1v the median detection was 0.97 for active-site drivers, 0.71 for non-catalytic regulatory drivers and 0.96 for LoF drivers, a difference of − 0.26 (95% CI − 0.39 to −0.18; clustered *p <* 0.001). ESM-2 650M (−0.19) and ESM1b (−0.17) behaved alike. AlphaMissense detected non-catalytic regulatory drivers better (0.91), but still less well than active-site drivers (−0.08; −0.12 to −0.05). Catalytic-domain activators were intermediate and did not differ significantly from active-site drivers for most predictors. The deficit for non-catalytic regulatory drivers did not depend on a single gene: without PIK3CA, median detection was 0.90 for ESM-2 650M, 0.82 for ESM-1v, and 0.80 for ESM1b; without EGFR, 0.71, 0.61, and 0.86, all below the active-site medians (*p ≤* 0.004). The earlier labelling with PIK3CA H1047 excluded gave the same result (ESM-1v 0.71, ESM-2 650M 0.78).

**Table 3.**
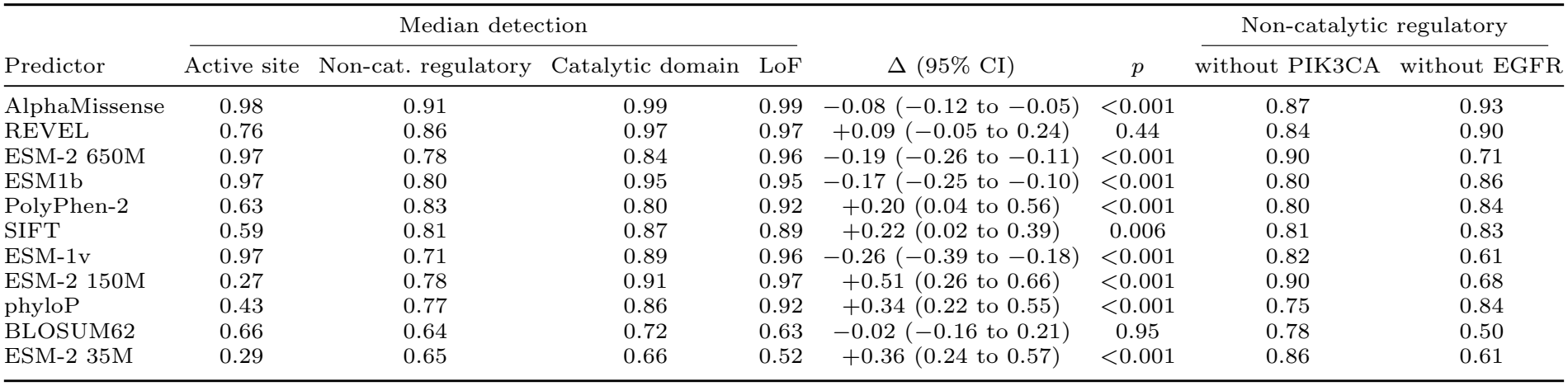
Drivers in non-catalytic regulatory domains were detected less well than active-site and loss-of-function drivers. Combined cohort. Detection = fraction of same-gene gnomAD controls that a driver outscores; columns 2–5 give class medians. Active site: IDH1 R132, IDH2 R172/R140 (*n* = 10). Non-catalytic regulatory: PIK3CA ABD, RBD, C2 and helical domains; EGFR and PDGFRA extracellular domains (*n* = 62). Catalytic-domain activators: kinase-domain drivers of PIK3CA, EGFR, PDGFRA and BRAF (*n* = 16). LoF: TP53 and PTEN (*n* = 156). Δ, non-catalytic regulatory minus active-site median, with 95% CI and *p* from a position-clustered bootstrap. Last two columns: non-catalytic regulatory median without PIK3CA (*n* = 36) or without EGFR (*n* = 33)

|  | Median detection |  |  |  |  |  | Non-catalytic regulatory |  |
| Predictor | Active site | Non-cat. regulatory | Catalytic domain | LoF | Δ (95% CI) | *p* | without PIK3CA | without EGFR |
|---|---|---|---|---|---|---|---|---|
| AlphaMissense | 0.98 | 0.91 | 0.99 | 0.99 | −0.08 (−0.12 to −0.05) | <0.001 | 0.87 | 0.93 |
| REVEL | 0.76 | 0.86 | 0.97 | 0.97 | +0.09 (−0.05 to 0.24) | 0.44 | 0.84 | 0.90 |
| ESM-2 650M | 0.97 | 0.78 | 0.84 | 0.96 | −0.19 (−0.26 to −0.11) | <0.001 | 0.90 | 0.71 |
| ESM1b | 0.97 | 0.80 | 0.95 | 0.95 | −0.17 (−0.25 to −0.10) | <0.001 | 0.80 | 0.86 |
| PolyPhen-2 | 0.63 | 0.83 | 0.80 | 0.92 | +0.20 (0.04 to 0.56) | <0.001 | 0.80 | 0.84 |
| SIFT | 0.59 | 0.81 | 0.87 | 0.89 | +0.22 (0.02 to 0.39) | 0.006 | 0.81 | 0.83 |
| ESM-1v | 0.97 | 0.71 | 0.89 | 0.96 | −0.26 (−0.39 to −0.18) | <0.001 | 0.82 | 0.61 |
| ESM-2 150M | 0.27 | 0.78 | 0.91 | 0.97 | +0.51 (0.26 to 0.66) | <0.001 | 0.90 | 0.68 |
| phyloP | 0.43 | 0.77 | 0.86 | 0.92 | +0.34 (0.22 to 0.55) | <0.001 | 0.75 | 0.84 |
| BLOSUM62 | 0.66 | 0.64 | 0.72 | 0.63 | −0.02 (−0.16 to 0.21) | 0.95 | 0.78 | 0.50 |
| ESM-2 35M | 0.29 | 0.65 | 0.66 | 0.52 | +0.36 (0.24 to 0.57) | <0.001 | 0.86 | 0.61 |

**Fig. 7.**
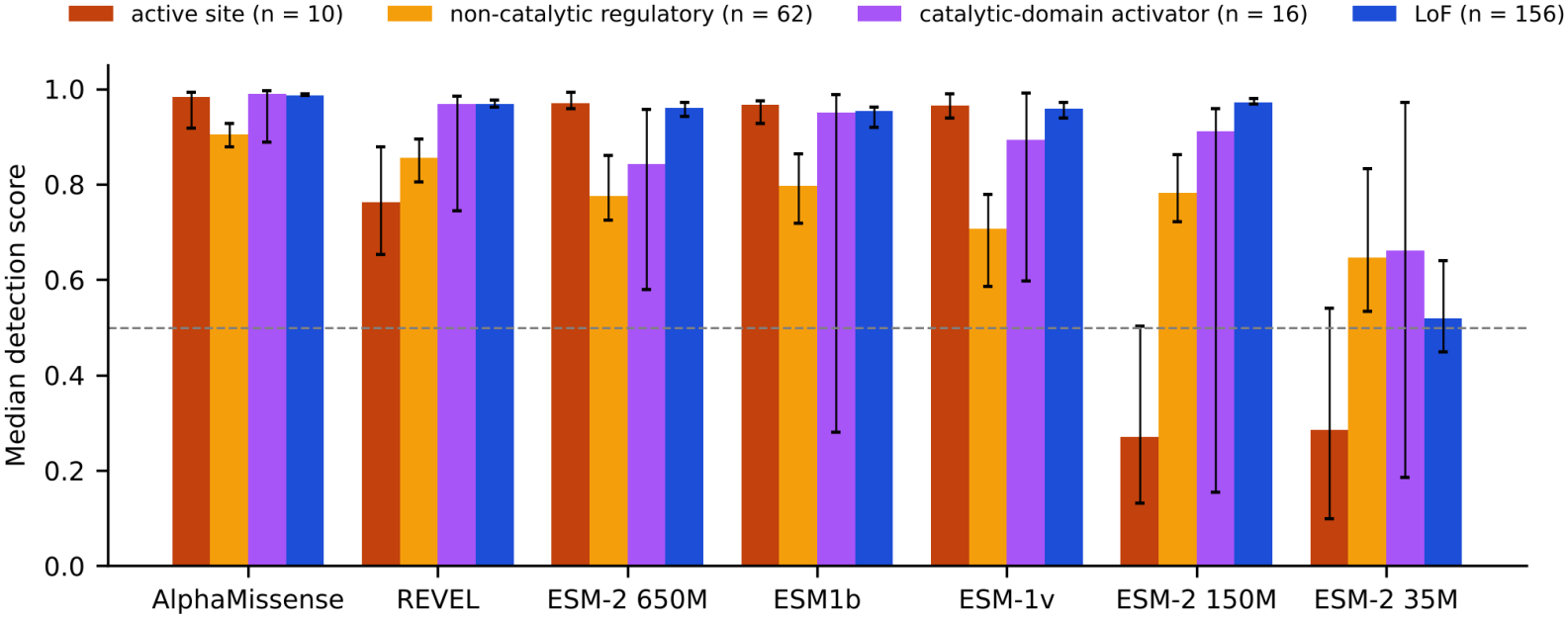
Predictors detect active-site and loss-of-function drivers but miss drivers in non-catalytic regulatory domains. Median detection score with 95% bootstrap intervals for active-site GoF drivers (*n* = 10), non-catalytic regulatory drivers (*n* = 62), catalytic-domain activators (*n* = 16) and LoF drivers (*n* = 156) in the combined cohort; dashed line, chance. GoF gain-of-function, LoF loss-of-function

The structural context of these drivers explains why. Non-catalytic regulatory drivers were far more exposed (median RSA 0.22; 48% exposed) than LoF drivers (0.06; 14%; *p* = 2.4 *×* 10^−8^) and active-site drivers (0.08; none exposed; *p* = 0.015). Yet they were not less conserved than LoF drivers (median phyloP 6.8 vs 7.2; *p* = 0.87). Within the PIK3CA and EGFR regulatory drivers, those at an interface were detected less well by ESM-1v than those elsewhere (median 0.56 vs 0.78; *p* = 0.011), with the same direction for ESM-2 650M (0.69 vs 0.82; *p* = 0.10) and ESM1b (0.73 vs 0.81), whereas AlphaMissense detected both equally (0.90 vs 0.90). Within EGFR, PIK3CA, TP53 and PTEN, distance from the nearest functional site predicted lower detection for AlphaMissense (*ρ* = −0.35), ESM1b (−0.24) and ESM-1v (−0.21), but not for ESM-2 650M (*ρ* = −0.08, *p* = 0.24). Because the active-site class contains only IDH1 and IDH2 drivers, the contrast with active-site drivers cannot be separated from gene identity; the contrast with LoF drivers and the interface analysis do not share this limitation.

Individual drivers illustrate these patterns and their exceptions; drivers on which predictors disagreed with each other or with the clinical label are summarised in Table S6 in Online Resource 1.

#### PIK3CA E542K and E545K

These helical-domain hotspots disrupt the inhibitory interface with the nSH2 domain of the regulatory subunit (Burke et al, 2012; Miller et al, 2014), and both positions lie at the p110*α*–p85*α* interface in 4OVU. Both are highly conserved (phyloP 7.7) yet surface-exposed (RSA 0.76 and 0.47), with pLDDT above 90. ESM-1v ranked E542K at the 3rd percentile of PIK3CA substitutions and ESM-2 650M at the 36th, whereas AlphaMissense ranked it at the 57th and E545K at the 73rd. Their z-score differences (−1.7 and −1.4) were among the most negative of any driver. A charge reversal on a conserved surface is the case that sequence-likelihood scoring handles worst: nothing in single-sequence statistics marks the surface as an interface.

#### PIK3CA H1047R

The kinase-domain hotspot, a catalytic-domain activator under the domain rule, was missed by every predictor, including AlphaMissense (28th percentile), ESM1b (14th) and ESM-2 650M (36th). H1047R enhances membrane binding, mimicking a step in natural activation (Burke et al, 2012); its modest pLDDT (83) and burial (16 contacts) give AlphaMissense no structural advantage.

#### IDH1 R132H

The defining mutation of IDH-mutant glioma lies in the active site and confers neomorphic production of 2-hydroxyglutarate (Dang et al, 2009). It is buried (26 contacts) and confidently modelled (pLDDT 97). ESM-1v, ESM1b and ESM-2 650M ranked it at the 81st, 88th and 90th percentiles, in line with AlphaMissense (80th), whereas the smaller ESM-2 models did not (47th and 44th).

#### EGFR extracellular drivers

A289V, R108K and G598V activate EGFR through its ectodomain (Lee et al, 2006); A289 and G598 lie at the receptor dimer interface in 3NJP. AlphaMissense placed them at the 59th, 65th, and 59th percentiles, and ESM-2 650M at the 48th, 46th, and 75th; REVEL was the exception for R108K (90th).

#### BRAF V600E

Here the pattern reversed. ESM-1v (98th percentile), ESM1b (94th) and ESM-2 650M (79th) ranked V600E above AlphaMissense (72nd). V600 lies in an activation segment modelled with low confidence (pLDDT 49), and the positive z-score difference (+1.3) reflects AlphaMissense’s lenient treatment of low-confidence regions.

#### TP53 Y220C and PTEN R130Q

TP53 Y220C, which destabilises the DNA-binding domain through a surface cavity, was ranked at the 92nd percentile by REVEL but the 67th by AlphaMissense, 64th by ESM-1v and 70th by ESM-2 650M. PTEN R130Q, in the catalytic P-loop, was ranked at the 88th percentile by AlphaMissense but only the 56th by ESM-2 650M.

### 3.5 Larger ESM-2 models recover active-site but not regulatory drivers

ESM-2 35M was close to chance on both classes (raw AUROC 0.53 for GoF and 0.60 for LoF). ESM-2 150M discriminated LoF drivers well (0.90) but not GoF drivers (0.61), and ESM-2 650M raised GoF discrimination to 0.77, with LoF unchanged at 0.89. The gain came from active-site drivers: from 150M to 650M parameters their median detection rose from 0.27 to 0.97, whereas detection of non-catalytic regulatory drivers stayed at 0.78 (Table 3). Among all substitutions in IDH1, R132H ranked at the 47th and 44th percentiles under the 35M and 150M models but at the 90th under the 650M model (Fig. 8), and positional sensitivity at IDH1 residue 132 rose from the 14th and 24th percentiles to the 97th (Table S3 in Online Resource 1). The PIK3CA hotspots, however, ranked between the 2nd and 45th percentiles under every ESM-2 model, while ESM-2 650M placed the PIK3CA catalytic residue 776 at the 97th percentile of positional sensitivity (Fig. S1 in Online Resource 1). Larger models were not available to us, so these results cover only 35M to 650M parameters.

**Fig. 8.**
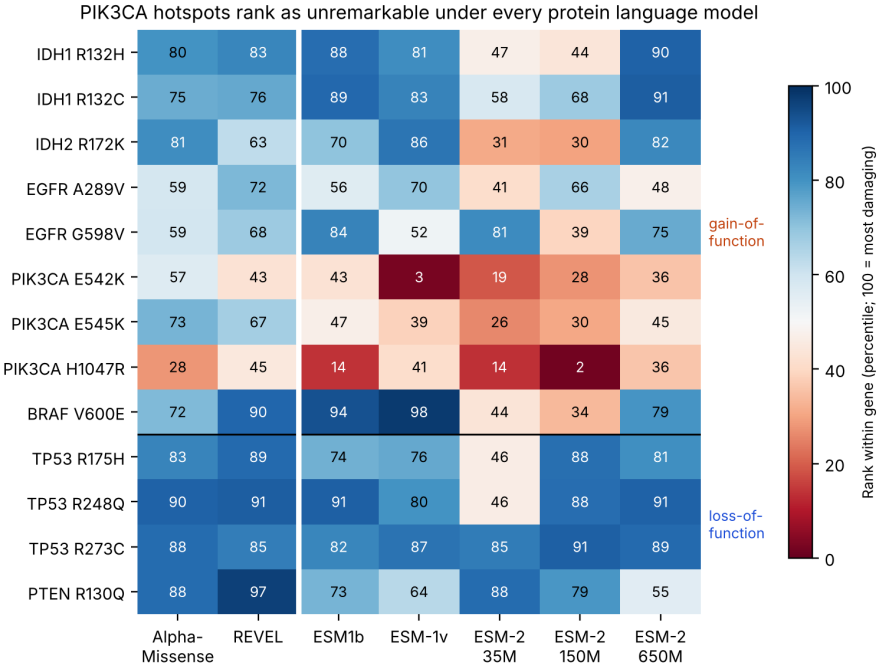
PIK3CA hotspots rank as unremarkable under every protein language model. Percentile rank of each canonical glioma hotspot among all scored substitutions in the same gene (100 = most damaging), by predictor. Rows above the line are GoF hotspots and rows below are LoF hotspots. GoF gain-of-function, LoF loss-of-function

The masked-marginal check gave the same picture. Over 9,310 substitutions at 490 positions, masked-marginal and wild-type-marginal ESM-2 650M scores correlated at *ρ* = 0.98 (0.94–0.99 per gene). Against the 447 gnomAD controls at these positions, median detection under the two scores was 0.98 and 1.00 for active-site drivers, 0.85 and 0.85 for non-catalytic regulatory drivers and 0.94 and 0.94 for LoF drivers, and the within-gene GoF–LoF gap was 0.16 under both (Fig. S3 in Online Resource 1). The deficit is therefore not an artefact of the faster scoring scheme.

### 3.6 Calibrated thresholds assign benign evidence to regulatory drivers

Under ClinGen thresholds, the three calibrated predictors gave benign-supporting (BP4) evidence to almost no active-site or LoF drivers (Fig. 9; Table S12 in Online Resource 1). For non-catalytic regulatory drivers, AlphaMissense and REVEL each assigned BP4 to 2 of 62 (3.2%), whereas ESM1b assigned it to 12 (19.4%) and to 4 of 15 catalytic-domain activators (26.7%). Pathogenic-supporting (PP3) evidence showed the same ordering: AlphaMissense assigned PP3 to 69% of non-catalytic regulatory drivers, REVEL to 44% and ESM1b to 21%, against 92%, 96% and 70% of LoF drivers. In gnomAD controls, the predictors assigned BP4 to 43–57% of variants, so the low rate in drivers was not because BP4 is rarely used.

**Fig. 9.**
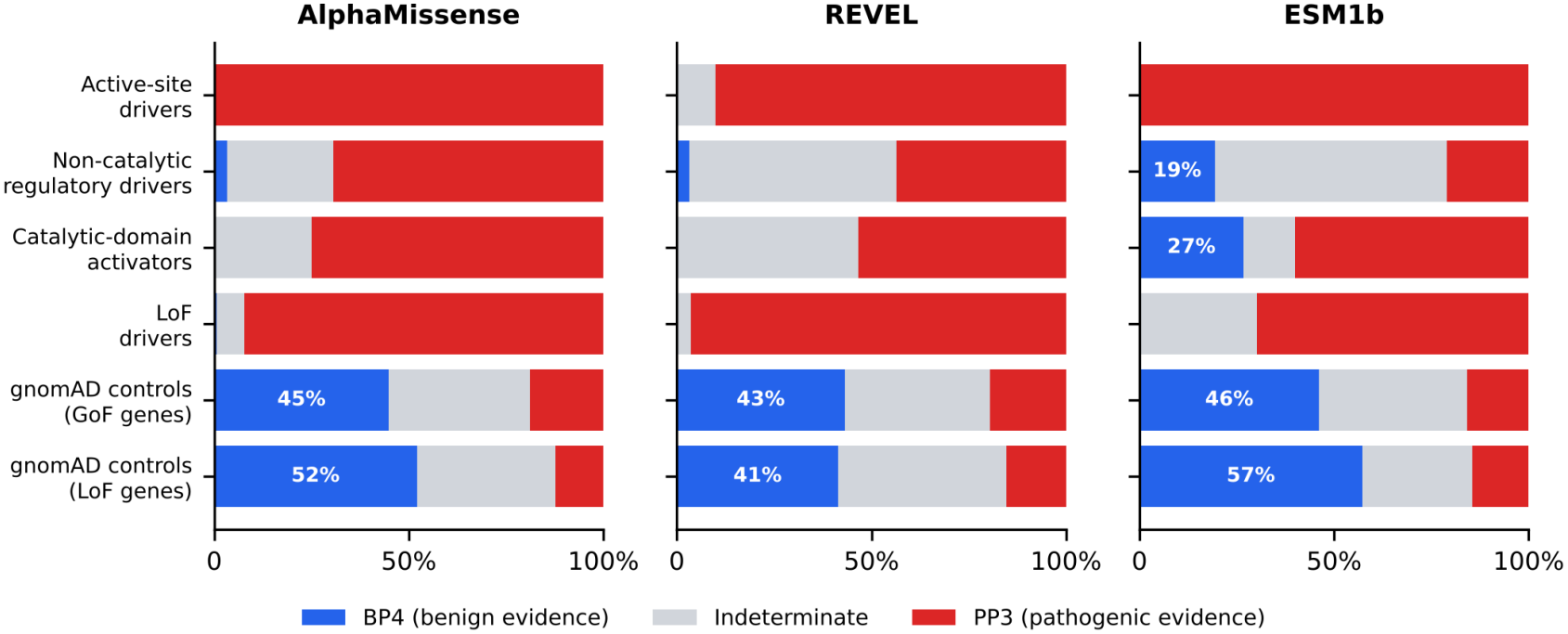
Under ClinGen thresholds, ESM1b gives benign evidence to regulatory drivers. Proportion of variants in the benign-supporting or stronger (BP4), indeterminate and pathogenic-supporting or stronger (PP3) ranges of published calibrations for AlphaMissense and ESM1b (Bergquist et al, 2025) and REVEL (Pejaver et al, 2022), by driver class (combined cohort) and for gnomAD controls. Percentages label BP4 bars above 4%. GoF gain-of-function, LoF loss-of-function

A safeguard that withholds BP4 in the non-catalytic regulatory domains of the oncogenes reduced the GoF drivers receiving benign evidence from ESM1b from 17 of 93 to 5. Its cost was that 511 of 2,012 gnomAD controls in GoF genes (25%) lost BP4 and became indeterminate. For AlphaMissense and REVEL, the same safeguard removed BP4 from 2 of 3 affected drivers, at the cost of 501 and 529 controls.

## 4 Discussion

PLMs separated glioma LoF drivers from population variants almost perfectly but missed many GoF drivers. Part of the pooled deficit reflected differences between genes: within genes, it disappeared for AlphaMissense but persisted for ESM-1v, ESM-2 150M and ESM1b. The clearest signal lay within the GoF genes themselves. Drivers in non-catalytic regulatory domains, which in PIK3CA and EGFR concentrate at protein interfaces, were detected less well than active-site, catalytic-domain and LoF drivers by every PLM, and under clinical thresholds ESM1b assigned benign evidence to one in five of them.

### 4.1 Biological interpretation of the deficit

The comparison with AlphaMissense explains much of the deficit. Across all possible substitutions, PLMs rated conserved positions and aromatic wild types as less damaging than AlphaMissense, and disordered regions as more damaging, under both z-score and rank normalisation. Non-catalytic regulatory drivers sat at positions as conserved as LoF positions but far more exposed, and many lay at the interfaces through which the regulatory subunit inhibits PIK3CA and through which EGFR dimerises. At exposed interface residues of PIK3CA, PLMs scored substitutions as less damaging than AlphaMissense, and ESM-1v detected interface drivers less well than other regulatory drivers, whereas AlphaMissense detected both equally. A conserved surface residue at an interface is where structural context should help, and it did.

Activation mechanism adds a further layer. A masked language model scores a substitution by how unusual it is among related natural sequences. That captures loss of a constrained residue, and catalytic residues and the structural core are where LoF and active-site drivers lie. Activating mutations at regulatory interfaces instead release autoinhibition or enhance a dynamic step in activation (Burke et al, 2012; Wan et al, 2004). A likelihood score has no term for a gain of function, and nothing in a single sequence marks a surface as an inhibitory interface. Between 35M and 650M parameters, ESM-2 learned the constraint at the IDH active site but not the significance of the PIK3CA and EGFR regulatory surfaces. Whether larger models, or PLMs that encode structure, close this gap remains to be tested.

Individual drivers show that the pattern is not absolute. BRAF V600E, in a low-confidence activation segment, was detected better by PLMs than by AlphaMissense. PIK3CA H1047R was missed by every predictor, presumably because it acts through membrane binding, which no predictor represents. TP53 Y220C and PTEN R130Q show that PLMs can also under-rate LoF drivers at single residues.

### 4.2 Implications for clinical decision-support systems

Variant effect scores increasingly enter clinical genomics through automated pipelines and decision-support systems, which map them to ACMG/AMP evidence codes using calibrated thresholds (Pejaver et al, 2022; Bergquist et al, 2025). We derived these calibrations largely from variants in which loss of function is the mechanism, and our results show what that means for activating drivers. AlphaMissense and REVEL rarely assigned benign evidence to glioma GoF drivers, but they often left regulatory drivers indeterminate rather than pathogenic. ESM1b assigned benign evidence to 19% of non-catalytic regulatory drivers and 27% of catalytic-domain activators, so an automated pipeline that applies its BP4 threshold would count evidence against pathogenicity for a substantial minority of real oncogenic drivers.

Three practical recommendations follow for systems that integrate PLM scores. First, record the gene’s disease mechanism alongside each score and display it to the reviewer, because the same score carries different evidential weight in an oncogene and in a tumour suppressor. Second, treat a low PLM score in the non-catalytic regulatory domains of oncogenes as uninformative rather than benign. Our safeguard removed benign evidence from most affected drivers, but at a real cost: a quarter of population variants in these genes also lost BP4, so the safeguard trades specificity for sensitivity and should be applied where missing an activating driver is the costlier error, as in tumour profiling for targeted therapy. Third, prefer structure-aware predictors for oncogenes and report performance by gene and mechanism when validating a pipeline, as recommended for per-gene calibration (Lee, 2026). Mechanism-aware methods such as PreMode (Zhong et al, 2025) and LoGoFunc (Stein et al, 2023), and structural clustering (Gerasimavicius et al, 2022, 2025), are natural complements.

### 4.3 Comparison with previous studies

Earlier studies reported the GoF deficit in Mendelian disease (Gerasimavicius et al, 2022; Hopkins et al, 2023) and across cancers (Lee, 2026) (Table S14 in Online Resource 1). Our glioma results agree in direction and predictor ordering, with PLMs among the most affected, consistent with Lee (2026) and contrary to the balanced PLM behaviour reported for a single ion channel (Pillai et al, 2026). Our within-gene analysis adds that much of the pooled deficit of the best structure-aware predictor reflects gene composition, consistent with the wide per-gene variation in VEP performance (Fawzy and Marsh, 2024). The residue-level patterns agree with findings that VEPs and multiplexed assays diverge at charged surface residues and in disordered regions (Livesey and Marsh, 2026), and with the structural picture of mild, clustered oncogene mutations (Chillón-Pino et al, 2024). The scale result is consistent with reports that zero-shot fitness prediction plateaus beyond moderate size (Hou et al, 2026; Gordon et al, 2025) and that likelihood partly reflects phylogeny and sampling (Pugh et al, 2025). To our knowledge, no earlier study has separated GoF drivers by a domain-based mechanism, tested their interface location, or measured how often calibrated thresholds assign benign evidence to them.

### 4.4 Strengths and limitations

Strengths include a glioma-specific panel with recurring activation mechanisms; 11 predictors of three types; within-gene gaps with position- and gene-clustered bootstraps; replication in germline variants, an independent cohort, an external-only set and a stricter driver set; exhaustive scoring of all 231,990 substitutions under two normalisations; structural features from AlphaFold models and experimental complexes; a same-family model-size series with a masked-marginal check; and an assessment under published clinical thresholds.

The study has several limitations. First, the panel covers 12 genes. With six genes per class, gene-level intervals for the pooled gap are wide, and the active-site class contains only IDH1 and IDH2 drivers, so the contrast between regulatory and active-site drivers cannot be separated from gene identity; the contrasts with LoF drivers, between interface and other regulatory drivers, and the leave-one-gene-out analyses are less affected. Second, we defined mechanism classes by domain boundaries after the original analysis, and the interface analysis covers only PIK3CA and EGFR. Third, recurrence does not prove that every driver is functional; we could not identify hypermutated samples, although a stricter recurrence threshold gave the same results, and gnomAD variants are not all benign. Fourth, we derived burial, accessibility, and disorder from predicted structures, and NF1 lacked a full-length model. Fifth, ESM-1v was represented by one or two of its five ensemble members, ESM-2 models larger than 650M parameters and structure-aware PLMs such as SaProt (Su et al, 2024) were not evaluated, and the masked-marginal check covered a subset of positions. Sixth, we did not compare cancer-specific predictors such as CHASMplus (Tokheim and Karchin, 2019) or BoostDM (Muiños et al, 2021) or validate against multiplexed assays, which are available for several of these genes. Finally, ClinGen calibrations exist for only three predictors, and we evaluated the safeguard on the same variants that motivated it.

### 4.5 Conclusions

In summary, the strong overall performance of PLMs on glioma variants conceals a blind spot for activating drivers in non-catalytic regulatory domains. Within genes, the GoF deficit vanished for AlphaMissense but persisted for several PLMs. Compared with AlphaMissense, PLMs underweighted conserved and aromatic residues and overweighted disordered regions, and they missed drivers at the regulatory interfaces of PIK3CA and EGFR, which are conserved but exposed. Between 35M and 650M parameters, larger ESM-2 models recovered active-site drivers such as IDH1 R132H but not regulatory ones. Under clinical thresholds, ESM1b would assign benign evidence to one in five regulatory drivers. Decision-support systems that use PLM scores should record and display gene mechanism, treat low scores in oncogene regulatory domains as uninformative, and report validation by gene and mechanism. Larger, structure-aware models, cancer-specific predictors, and multiplexed assay data are the next tests.

## Abbreviations

AUROC: Area under the receiver operating characteristic curve
BP4: Benign supporting computational evidence
GoF: Gain of function
LoF: Loss of function
LOGO: Leave one gene out
PDB: Protein Data Bank
pLDDT: Predicted local distance difference test
PLM: Protein language model
PP3: Pathogenic supporting computational evidence
RSA: Relative solvent accessibility
TCGA: The Cancer Genome Atlas

## Supplementary Information

The online version contains supplementary material. Online Resource 1 (ESM_1.pdf) contains Notes S1 and S2, Tables S1–S14 and Figs. S1–S3, and is also openly available in Zenodo (Al-Quraishi, 2026a) (https://doi.org/10.5281/zenodo.24101511).

## Acknowledgements

The author thanks Dr Omar Al. Boridi (Melbourne Institute of Technology) for serving as the independent second rater for the biological-readiness scores in Online Resource 1.

## Author contributions

T.A.-Q.: conceptualisation, methodology, data curation, software, formal analysis, investigation, validation, visualisation, readiness scoring (first rater, Online Resource 1), and writing (original draft, review and editing). The author read and approved the final manuscript.

## Funding

This research received no specific funding.

## Data availability

All input data are public: cBioPortal (https://www.cbioportal.org), gnomAD (https://gnomad.broadinstitute.org), ClinVar (https://www.ncbi.nlm.nih.gov/clinvar), the AlphaFold Protein Structure Database (https://alphafold.ebi.ac.uk), UniProt (https://www.uniprot.org), the Protein Data Bank (https://www.rcsb.org; 4OVU, 4JPS, 3NJP), the AlphaMissense predictions and dbNSFP v4 (https://www.dbnsfp.org, academic licence). Variant labels, PLM scores for all 231,990 substitutions, residue features, interface annotations and all result tables are openly available in Zenodo (Al-Quraishi, 2026b) (https://doi.org/10.5281/zenodo.24100742). dbNSFP-derived scores are not redistributed because of their licence. Code to reproduce all analyses, tables and figures is available from the corresponding author upon reasonable request.

## Declarations

### Conflict of interest

The author declares no competing interests.

### Ethical approval and consent to participate

Not applicable. This study is a secondary analysis of publicly available, de-identified variant data; no participants were recruited or contacted, and no identifiable personal information was accessed.

### Consent for publication

Not applicable.

### Use of AI tools

Claude Opus 5.5 (Anthropic) was used only for proofreading and language editing across all sections of this manuscript and for reviewing the analysis and simulation code. The author reviewed all suggestions before adopting them and executed the entire pipeline independently in a second computing environment, matching the logistic regression outputs. The author assumes full responsibility for the content.

## Notes

https://doi.org/10.5281/zenodo.24100742

https://doi.org/10.5281/zenodo.24101511

### Competing Interest Statement

The authors have declared no competing interest.

